# Functional Analysis of CYP-33E2 and 17,18-EEQ in the Maintenance of Locomotion in Response to Oxidative Stress in *Caenorhabditis elegans*

**DOI:** 10.64898/2026.12.07.771794

**Authors:** Momoka Yonekawa, Sayaka Hori

## Abstract

Oxidative stress not only damages cells and organs but also affects whole-animal locomotion. Mammalian cytochrome P450 (CYP) 2J2 and its lipid metabolites have been reported to exert protective effects against oxidative stress at the cellular and organ levels. However, their effects on whole-animal locomotion remain unclear. In *Caenorhabditis elegans*, CYP-33E2, a homolog of human CYP2J2, has been reported to produce 17,18-epoxyeicosatetraenoic acid (17,18-EEQ), an epoxy fatty acid derived from eicosapentaenoic acid (EPA), and to be involved in the regulation of pharyngeal pumping frequency. However, its role in whole-animal locomotion under stress conditions remains unclear. In this study, we investigated the contribution of CYP-33E2 to whole-animal locomotion under oxidative and osmotic stress. Knockdown of *cyp-33e2* by feeding RNAi reduced locomotion under oxidative stress induced by H_2_O_2_.

In contrast, no significant effects of *cyp-33e2* knockdown on locomotion were detected under hypoosmotic stress induced by pure water or hyperosmotic stress induced by sorbitol. Furthermore, exposure to 17,18-EEQ ameliorated the impairment of locomotion in *cyp-33e2* RNAi worms under oxidative stress. These results suggest that CYP-33E2 and 17,18-EEQ are involved in the maintenance of whole-animal locomotion in response to oxidative stress in *C. elegans*.

## Introduction

Oxidative stress not only damages cells and organs but also affects locomotion at the whole-animal level [1]. The cardiovascular system is particularly susceptible to oxidative stress, and excessive reactive oxygen species (ROS) can impair vascular endothelial function and cardiac contractility [2].

Cytochrome P450 enzyme CYP2J2, which is expressed in the cardiovascular system, metabolizes polyunsaturated fatty acids (PUFAs) to produce various bioactive lipids [3]. CYP2J2 and its metabolites have been reported to exert protective effects against oxidative stress at the cellular and organ levels [4,5]. However, how the physiological functions of CYP2J2 contribute to the maintenance of locomotion at the whole-organism level under oxidative stress remains unclear.

The nematode *Caenorhabditis elegans* (*C. elegans*) is a model organism with a transparent body that allows *in vivo* analysis of organ function, physiological changes at the organismal level, and whole-animal locomotion [6,7]. The pharynx of *C. elegans* has been used as a functional model of the mammalian heart because it exhibits autonomous rhythmic contractions, known as pharyngeal pumping [8].

Interestingly, *C. elegans* CYP-33E2, a homolog of human CYP2J2, is expressed in the pharynx [9] and regulates the frequency of pharyngeal pumping [10]. Therefore, *C. elegans* may serve as a useful model for investigating the physiological roles of CYP2J2/ CYP-33E2 involved in the regulation of circulatory and contractile function at the whole-animal level.

CYP-33E2 metabolizes long-chain PUFAs and produces 17,18-EEQ as one of its major metabolites [9]. In *C. elegans*, administration of 17,18-EEQ to *fat-3* mutants defective in long-chain PUFA biosynthesis ameliorates the impaired foraging behavior to reoxygenation following anoxia [11]. However, whether 17,18-EEQ contributes to the maintenance of locomotion under oxidative stress induced by an exogenous oxidant remains unclear.

In this study, we examined the roles of CYP-33E2 and its metabolite 17,18-EEQ in the maintenance of whole-animal locomotion in *C. elegans* under oxidative stress by hydrogen peroxide. Here, we report that knockdown of *cyp-33e2* reduced locomotion under oxidative stress and that this impairment was ameliorated by exposure to 17,18-EEQ.

## Materials and Methods

### Strains

The wild-type *C. elegans* strain N2 was used in this study. Worms were maintained at 15–20 °C on nematode growth medium (NGM) plates containing 67 µg/mL streptomycin and 10 µg/mL nystatin and seeded with *Escherichia coli* OP50-1 as a food source, according to previous reports [12,13].

### Microscopy

Videos were recorded using an SZX16 microscope (OLYMPUS) equipped with a HAS-U1b high-speed camera (DITECT, CU12AVOMH1) and the HAS-X Viewer software (version 1.6.3.6). Images were extracted from the recorded videos using VLC media player (version 3.0.23, 64-bit).

### Feeding RNAi

Feeding RNAi was performed as previously described, with some modifications [13,14]. The *cyp-33e2* RNAi clone (clone ID: sjj_F42A9.5; derived from the Ahringer RNAi library; DNAFORM) was used. A *Venus* RNAi clone [15], which targets a sequence absent from the *C. elegans* genome, was used as a control. Both RNAi clones were maintained in *E. coli* HT115 (DE3).

Bacterial clones were grown overnight (12–16 h) on LB agar plates containing ampicillin (37.6 µg/mL) at 37 °C. Several colonies were cultured overnight (12–16 h) in LB broth containing ampicillin (50 µg/mL) with shaking at 37 °C and 180 rpm. The cultures were diluted fourfold with fresh LB broth containing ampicillin (50 µg/mL) and incubated under the same conditions for an additional 2–3 h. Each culture (70 µL) was seeded onto 3.5-cm RNAi NGM plates containing ampicillin (50 µg/mL) and 1 mM isopropyl β-D-1-thiogalactopyranoside (IPTG), followed by incubation at 25 °C for approximately 20 h. One L4 larva per plate was cultured at 20 °C for approximately 4 days. Day 1 adults of the F1 generation were used for experiments.

### Stress Assay

All assays were performed using Day 1 adult worms in a 96-well cell culture plate (Greiner Bio-One, 655180) [16]. For the oxidative stress assay, 2–4 worms were transferred into a well containing 100 µL of 10 mM H O prepared in M9 buffer, and incubated for 30 min at 20 °C with shaking at 100 rpm [17].

The behavior of each worm was then recorded for 10 s in the H O solution and classified into the following three categories according to locomotor activity: immotile, with no movement or only slight body movement (+); partially motile, with movement restricted to the head or tail (++); and fully motile, with movement of the entire body (+++) (Fig. 1C). Locomotion was also quantified by measuring the maximum angler change in the body axis (Δθ), as described below.

**Figure 1.**
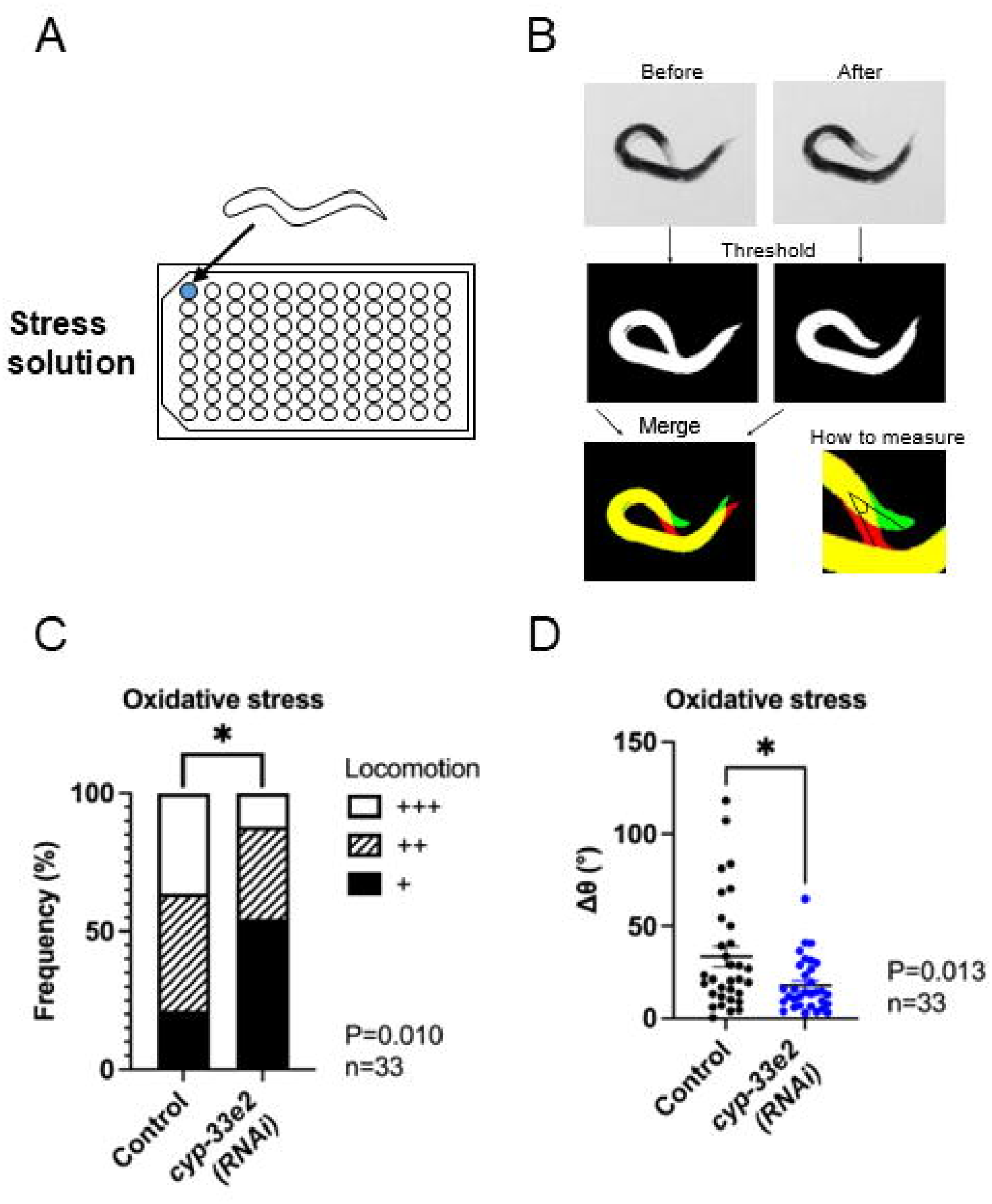
RNAi-mediated knockdown of *cyp-33e2* reduced locomotion under oxidative stress. (A) Procedure for the stress assay. (B) Example of the image-processing workflow used to measure Δθ with ImageJ. In the merged image, the worm before movement is shown in red, the worm after movement is shown in green, and overlapping regions are shown in yellow. (C) Classification of the locomotor activity of control RNAi and *cyp-33e2* RNAi worms under oxidative stress (n=33 per group). The three categories were defined as follows: no or only slight body movement (+); movement restricted to the head or tail (++); and movement of the entire body (+++). *P=0.010. (D) Maximum angular change in the body axis (Δθ) of control RNAi and *cyp-33e2* RNAi worms under oxidative stress (n=33 per group). Data are presented as the mean ± SEM.

For the hypoosmotic stress assay, 2–4 worms were transferred into a well containing 100 µL of pure water and incubated without shaking at room temperature for 30 min. The behavior of each worm was recorded for 10 s and classified into the following four categories according to locomotor activity: rigid, with the body remaining extended and motionless (−); immotile, with slight movement in part of the body (+); partially motile, with some movement but an inability to swim normally (++); and normally motile, with normal swimming activity (+++).

The hyperosmotic stress assay was performed as previously described [18]. Each worm was transferred into a well containing 100 µL of 800 mM sorbitol (Wako, 198-03755) in S-basal buffer. We then measured the time required for each worm to stop moving.

### 17,18-EEQ Treatment

17,18-EEQ treatment was performed as previously described, with some modifications [10]. OP50-1 bacteria were UV-killed by exposure to UV light (SANYO, MCV-B131F) for 1 h. A 25-µL aliquot of 10 µM 17,18-EEQ (Cayman Chemical, 50861) in M9 buffer was then added to the UV-killed OP50-1 lawn on each plate, followed by drying in the dark for approximately 20 min. To prevent oxidation, 17,18-EEQ was withdrawn from the container using a syringe (TERUMO, SS-01T) and a needle (TERUMO, NN-2038R) without opening the container. For the control group, M9 buffer containing an equivalent concentration of ethanol was used.

Day 1 adult worms were placed on each plate and incubated at 20 °C for 40 min for exposure to 17,18-EEQ or the control solution. The worms were then used for the stress assays.

### Image Processing and Angle Analysis

To quantitatively evaluate worm locomotion, the maximum angular change in the body axis (Δθ) was measured from the recorded videos [19] using ImageJ (version 1.53t; National Institutes of Health, USA). Because worms may move not only their entire body but also only their head or a part of their body, the body axis was defined as the centerline connecting the base of the moving body region to the nearest end of the body [19]. Δθ was measured as the angle between the body axes before and after the largest bending movement. When multiple candidate movements were identified, the largest Δθ was used.

Images were converted to 8-bit images, and the positions of the base of the moving body region were manually aligned between stacked images. When necessary, the Find Edges function was applied to clarify the outline of the worms. After binarization using the Threshold function, the two images were overlaid using the Merge Channels function, with the image before movement displayed in red and the image after movement displayed in green. Finally, Δθ was measured using the Angle Tool.

### Statistical Analysis

Statistical analyses were performed using GraphPad Prism 6 (GraphPad Software). Fisher’s exact test (Figs. 1C and 2A), an unpaired two-tailed Student’s t-test (Figs. 1D and 2B), and two-way analysis of variance (ANOVA) followed by Tukey’s multiple comparisons test (Fig. 3B) were used. The sample size (n) indicates the number of individual worms. Data in Figs. 1D, 2B, and 3B are presented as the mean ± standard error of the mean (SEM).

**Figure 2.**
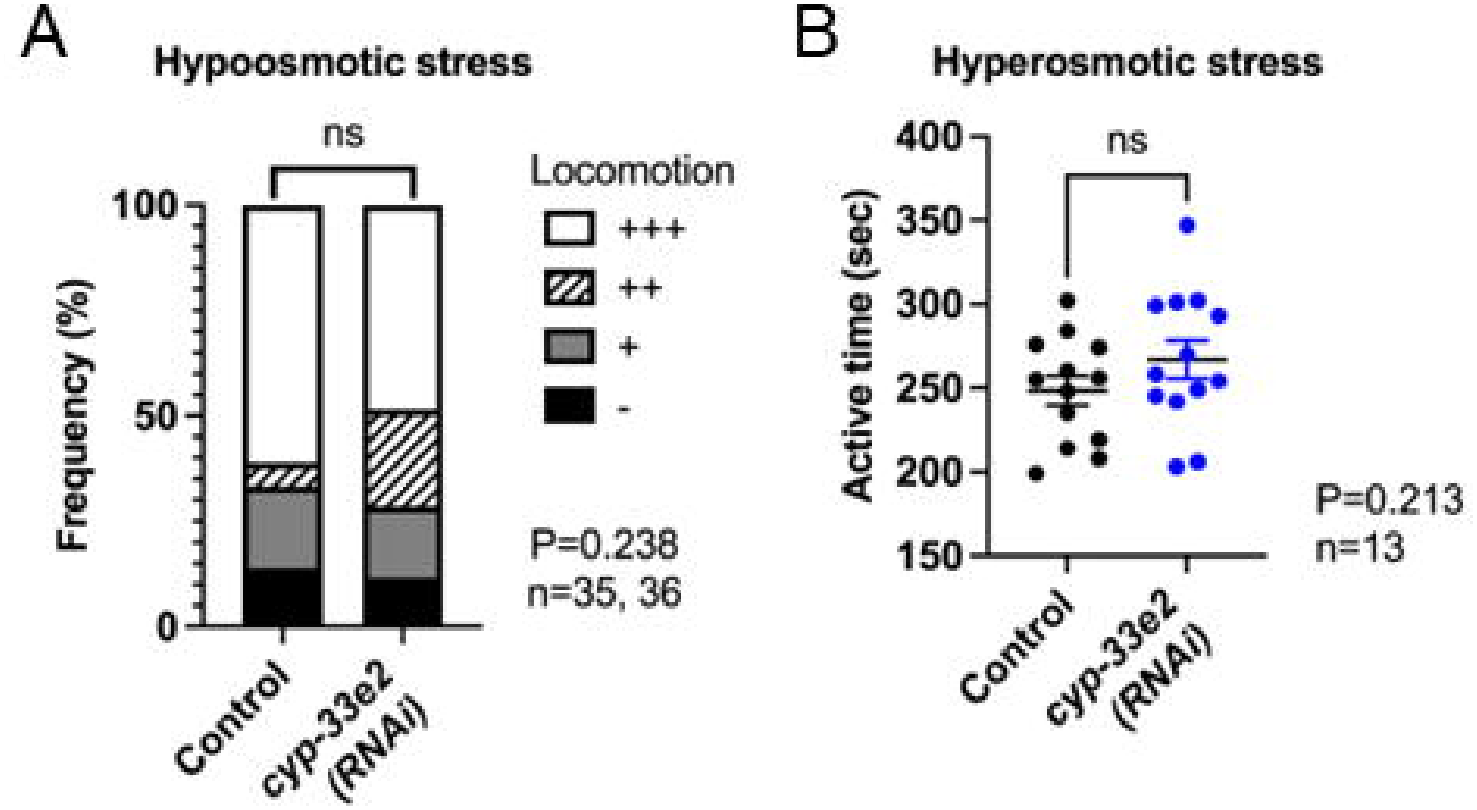
No significant effects of *cyp-33e2* knockdown on locomotion were observed in response to hypoosmotic or hyperosmotic stress. (A) Classification of locomotor activity in control RNAi and *cyp-33e2* RNAi worms under hypoosmotic stress (n=35, 36, respectively). The four categories were defined as follows: rigid, with the body remaining extended and motionless (−); immotile, with slight movement in part of the body (+); partial movement without normal swimming activity (++); and normal swimming activity (+++). (B) Time required for control RNAi and *cyp-33e2* RNAi worms to stop moving under hyperosmotic stress (n=13 per group). Data are presented as the mean ± SEM. ns, not significant.

**Figure 3.**
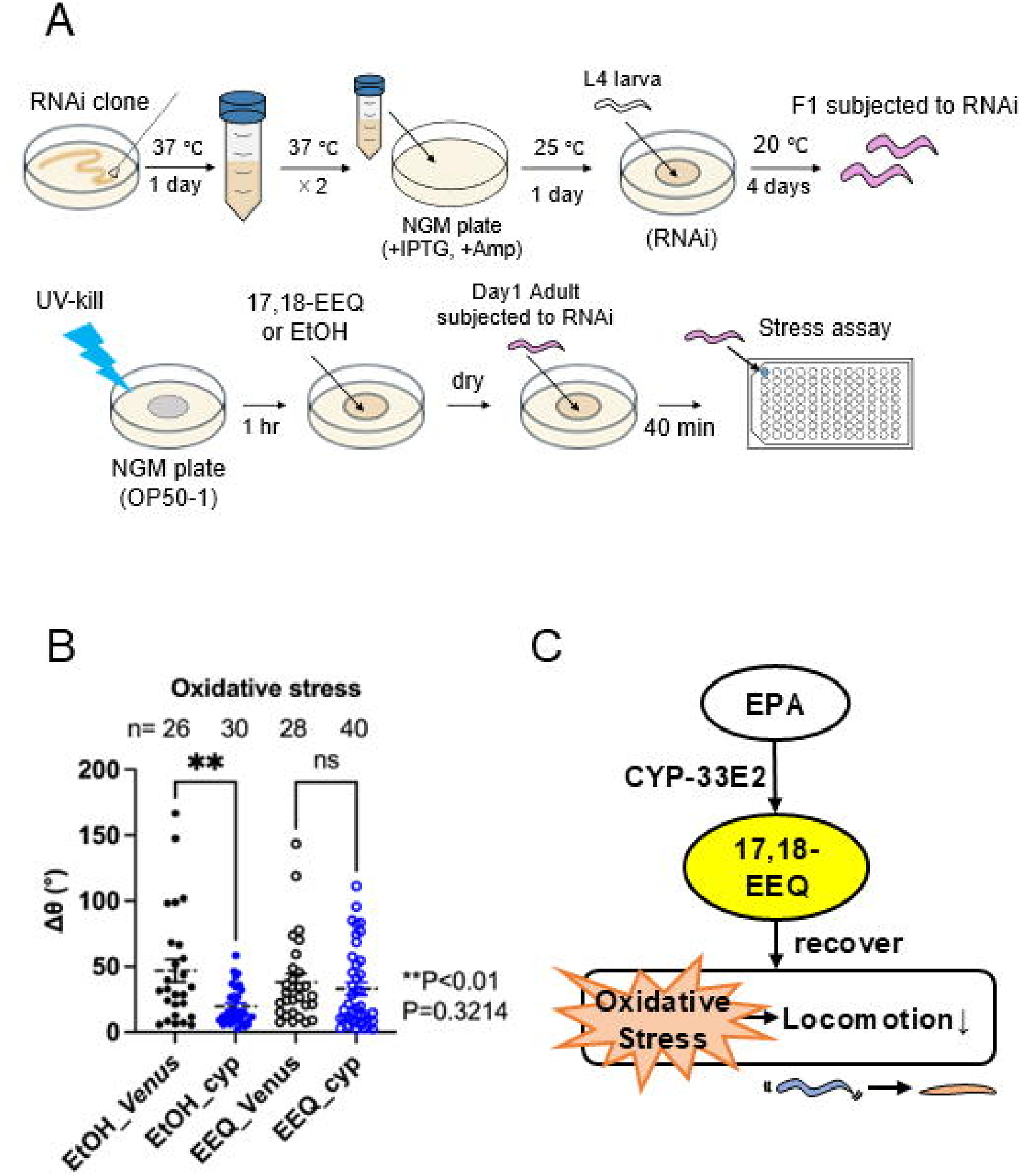
17,18-EEQ exposure improved locomotion in *cyp-33e2* RNAi worms under oxidative stress. (A) Procedure for feeding RNAi and 17,18-EEQ exposure. (B) Maximum angular change in the body axis (Δθ) in control RNAi and *cyp-33e2* RNAi worms exposed to ethanol or 17,18-EEQ, followed by oxidative stress (n=26, 30, 28, and 40, respectively). **P<0.01. Data are presented as the mean ± SEM. ns, not significant. (C) Schematic illustration of the proposed role of the EPA-derived lipid mediator 17,18-EEQ in the maintenance of locomotion in response to oxidative stress.

## Results

### RNAi knockdown of *cyp-33e2* impaired locomotion under oxidative stress

We performed feeding RNAi targeting *cyp-33e2* in *C. elegans* and examined locomotor responses to three types of environmental stress (Fig. 1A, B). First, locomotion was evaluated under oxidative stress treatment. The locomotor states were classified into three categories and compared. *cyp-33e2* RNAi group showed significantly reduced locomotor activity compared with the RNAi control group (P<0.05, n=33 per group) (Fig. 1C).

Because the classification of locomotor states may involve subjective judgment by the observer, the maximum angular change in the body axis (Δθ) was also introduced as a quantitative measure of locomotion (Fig. 1B). Measurement of Δθ under stress treatment revealed that the *cyp-33e2* RNAi group showed a significantly smaller angular change than the RNAi control group (P<0.05, n=33 per group) (Fig. 1D). Thus, both locomotor assessment methods yielded consistent results.

### RNAi knockdown of *cyp-33e2* had no significant effects on locomotion under hypoosmotic or hyperosmotic stress

To investigate whether this phenotype was also observed in response to environmental stresses other than oxidative stress, we performed hypoosmotic and hyperosmotic stress assays. Upon evaluating locomotion under hypoosmotic stress, no significant difference was detected between the control and *cyp-33e2* RNAi groups (P=0.238, n=35 and 36, respectively) (Fig. 2A).

Furthermore, in the hyperosmotic stress assay, we measured the time required for worms to stop moving under hyperosmotic stress conditions. However, no significant difference was detected between the control and *cyp-33e2* RNAi groups (P=0.213, n=13 per group) (Fig. 2B). Therefore, the locomotor phenotype observed in *cyp-33e2* RNAi worms under oxidative stress was not detected under the osmotic stress conditions examined in this study.

### 17,18-EEQ exposure ameliorated locomotion under oxidative stress in *cyp-33e2* RNAi **worms.**

The locomotor impairment observed in *cyp-33e2* RNAi worms raised the possibility that CYP-33E2-derived EEQs contribute to the maintenance of locomotion. However, because CYP-33E2 produces various lipids other than EEQs [9], the observed phenotype cannot be directly attributed to a reduction in EEQ levels.

Therefore, to investigate the effects of 17,18-EEQ on locomotion, *cyp-33e2* RNAi worms were exposed to 17,18-EEQ and subjected to oxidative stress (Fig. 3A). Comparison of the maximum angular change in the body axis (Δθ) under oxidative stress revealed that 17,18-EEQ exposure significantly ameliorated the impairment of locomotion in *cyp-33e2* RNAi worms (Fig. 3B).

## Discussion

The present findings suggest that CYP-33E2 and 17,18-EEQ are involved in the maintenance of locomotion in *C. elegans* under oxidative stress. These findings extend our understanding of the physiological roles of CYP2J2/CYP-33E2 and their lipid metabolites from the cellular and organ levels to the organismal level.

The cardiovascular system and the *C. elegans* pharynx are also affected by osmotic stress [20,21]. Therefore, we examined locomotion under osmotic stress to determine whether the observed phenotype was specific to oxidative stress.

As a result, no significant effects of *cyp-33e2* knockdown on locomotion were detected under either hypoosmotic or hyperosmotic stress conditions (Fig. 2). These findings suggest that, at least under the experimental conditions examined in this study, the physiological contribution of CYP-33E2 may depend on the type of stress. However, the mechanisms underlying this locomotor phenotype remain unclear. Further investigation is required to determine whether CYP-33E2 and 17,18-EEQ act by enhancing resistance to oxidative damage, directly detoxifying ROS, or promoting functional recovery from oxidative damage.

CYP-33E2 and 17,18-EEQ have previously been reported to regulate pharyngeal pumping [10]. The present findings suggest that their effects may extend beyond the regulation of pharyngeal function to whole-animal locomotion. Pharyngeal function regulated by CYP-33E2 may itself contribute to this organismal response through its roles in feeding and physiological homeostasis [22].

Exposure to 17,18-EEQ ameliorated the locomotor impairment observed in *cyp-33e2* RNAi worms under oxidative stress (Fig. 3B). This finding suggests that 17,18-EEQ may mediate, at least in part, the physiological effects of CYP-33E2 (Fig. 3C). However, whether and to what extent endogenous 17,18-EEQ levels are reduced by *cyp-33e2* knockdown remains to be determined. In addition, CYP-33E2 produces several lipid metabolites other than 17,18-EEQ [9], and these metabolites may also be involved. Further studies measuring the levels of 17,18-EEQ and other lipids in *C. elegans* using liquid chromatography coupled with mass spectrometry (LC-MS) [23] are needed to clarify the relationship between CYP-33E2-mediated lipid metabolism and the observed locomotor phenotype.

CYP-33E2 is a homolog of mammalian CYP2J2, and both enzymes produce 17,18-EEQ from eicosapentaenoic acid (EPA), a polyunsaturated fatty acid (PUFA) [9,24]. This shared metabolic activity, together with the present findings, may provide a basis for further investigation of the physiological roles of CYP2J2-derived lipid mediators at the whole-animal level.

## Acknowledgements

N2 and OP50-1 were provided by the Caenorhabditis Genetics Center (CGC), which is funded by NIH Office of Research Infrastructure Programs (P40 OD010440). We thank Prof. S. Mitani for providing the *Venus* RNAi clone. We thank all the members of the Hori laboratory for their experimental support.

## Author Contributions

M.Y.: Conceptualization, Investigation, Methodology, Formal analysis, Visualization, Writing – original draft. S.H.: Methodology, Project administration, Resources, Supervision, Validation, Funding acquisition, Writing – review & editing.

